# DishBrain outperformed by a Stationary Paddle: How Experimental Errors Explain Apparent Learning in Biological Neural Cultures

**DOI:** 10.64898/2026.12.18.775378

**Authors:** Johannes Tang Reuss, Anton Wøldike Friis

## Abstract

Kagan et al. (2022) reported that human and mouse cortical neurons grown *in vitro* learned to play simulated Pong, as evidenced by improvements in gameplay performance relative to controls. Reanalysing performance by serve number rather than elapsed time, we find that human and mouse cortical cultures consistently produce unusually long rallies on the same serves. Examining recordings of the original gameplay, we find that the angles at which the ball was served followed a fixed sequence that differed between stimulated cultures and Rest controls. The sequence presented to the stimulated cultures contained particularly easy serves after the initial five minutes against which subsequent performance was compared. We trace this discrepancy to an apparent interaction between the randomisation of serve angles and the delivery of feedback stimulation. Reconstructing the original Pong environment, we show that even a stationary paddle presented with the same serves exhibits a greater improvement in performance than either human or mouse cortical cultures. Our findings suggest that the reported learning effect is an artefact of the flawed experimental design rather than a consequence of neuronal adaptation.

## 2 Introduction

In 2022, Kagan et al. (2022a) reported that human and mouse cortical neurons grown *in vitro* could learn to play a simulated game of Pong and exhibited what the authors termed *sentience*, defined as the capacity to respond to sensory impressions through adaptive internal processes.

Using a platform called DishBrain, the authors connected neuronal cultures to a simulated Pong environment through a multielectrode array. Neuronal activity controlled the vertical movement of a paddle, while electrical stimulation conveyed information about the vertical position of the ball relative to the paddle. Successful hits were followed by predictable stimulation of the neuronal culture, whereas misses were followed by unpredictable stimulation. Drawing on the free energy principle and active inference, the authors hypothesised that the cultures would learn to return the ball to avoid unpredictable sensory input. Of particular relevance to our analysis is the Rest (RST) control condition, in which spontaneous neuronal activity controlled the paddle without the cultures receiving any sensory information or feedback from the game. This condition provides a baseline for the performance achievable through spontaneous neuronal activity without any possible learning or adaptation.

Learning was assessed through improvements in gameplay performance. In their first experiment, the authors compared the first five minutes (T1) with the subsequent fifteen minutes (T2) of gameplay. Both human and mouse cortical cultures receiving feedback stimulation exhibited significant increases in mean rally length (the number of consecutive hits before missing the ball), fewer misses on the initial serve, and a greater proportion of long rallies. None of the control groups exhibited the same pattern of significant improvements.

The reported speed of learning is particularly remarkable given the limited experience available to the cultures. A subsequent study by Khajehnejad et al. (2025) compared DishBrain with three established deep reinforcement learning algorithms (DQN, A2C and PPO). Given approximately 70 rallies, corresponding to a single 20-minute DishBrain session, only the biological cultures exhibited a significant increase in mean rally length between T1 and T2.

Puzzled by this apparent sample efficiency, we reanalysed the original experimental data to examine how performance developed from one rally to the next. We found that human and mouse cortical cultures performed exceptionally well on precisely the same serves.

Examining frame-by-frame gameplay recordings, we discovered that the angles at which the ball was served followed a fixed sequence across sessions. Importantly, stimulated cultures and Rest controls received *different sequences of serves*. The sequence presented to the stimulated cultures contained exceptionally favourable serves after the initial five minutes, allowing even a stationary paddle to achieve long rallies.

We find compelling evidence that this discrepancy arose because the same pseudorandom number generator was used both to determine serve angles and to select electrodes for feedback stimulation. Each delivery of random feedback when missing the ball appears to have consumed 20 random numbers that would otherwise have determined subsequent serves. The feedback mechanism itself thus appears to have inadvertently altered the difficulty of the game in favour of the stimulated neuronal cultures for which learning was claimed.

To determine whether this difference could account for the reported learning, we reconstructed the original Pong environment and introduced four non-adaptive controls, ranging from completely stationary paddles to paddles replaying movements recorded from unstimulated neuronal cultures. By construction, none could respond to the ball or learn from previous outcomes.

When presented with the same serves in the same order as the stimulated cultures, all four controls improved from T1 to T2. Three, including a completely stationary paddle, exhibited greater improvements than both human and mouse cortical cultures.

## 3 Reanalysis of Experimental Data

### 3.1 Anomalous learning curves

While Kagan et al. (2022a) report performance as a function of elapsed time, we examine performance as a function of serve number. Figure 1 shows mean rally length by serve number for human (HCC) and mouse (MCC) cortical cultures receiving feedback stimulation.

**Figure 1:**
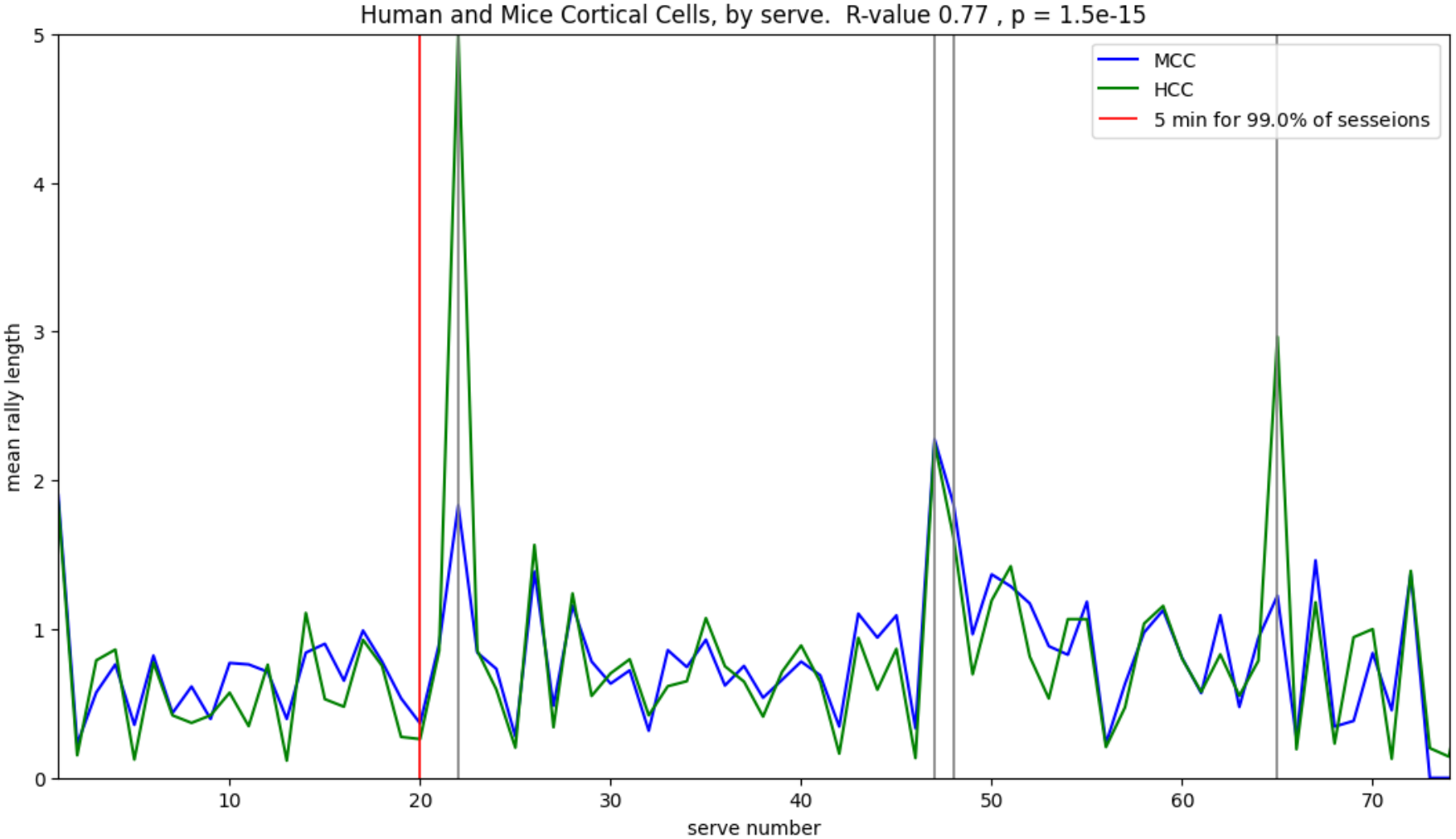
Mean rally length by serve number for stimulated human (HCC) and mouse (MCC) cortical cultures. Vertical grey lines mark the four smallest absolute serve angles extracted from the HCC and MCC gameplay recordings. The red line highlights the serve number which all but 1 mouse and 1 human have reached at least 5 min.

**Figure 2:**
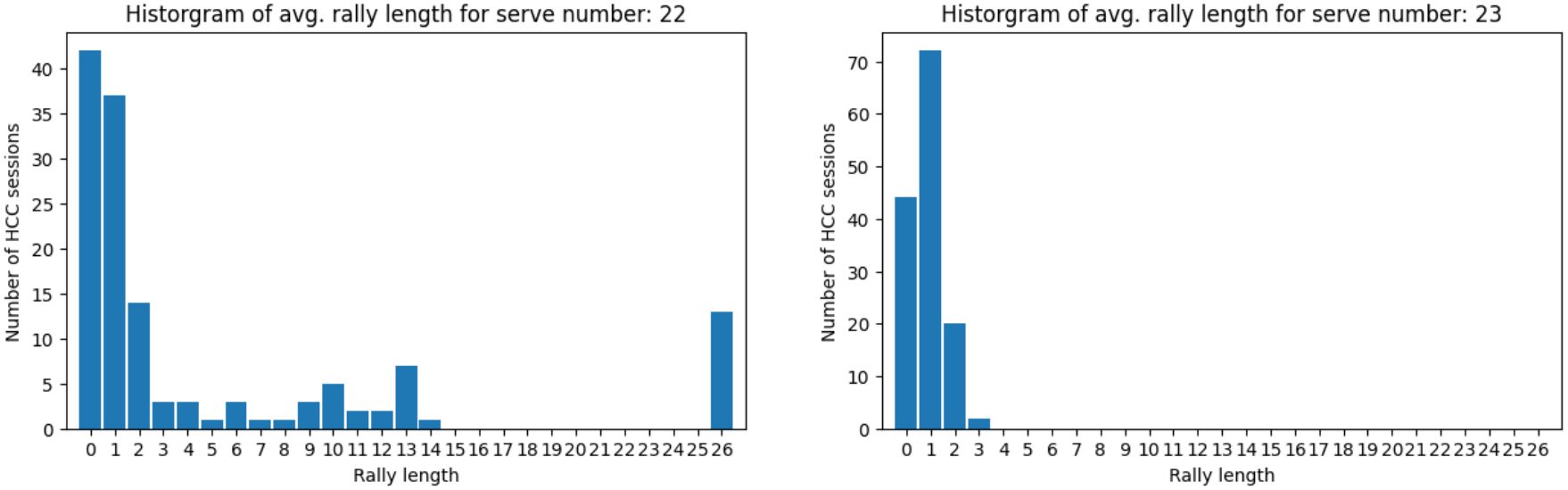
Distribution of rally lengths for serves 22 and 23 in stimulated human cortical cultures. Serve 22 exhibits a distinct cluster of exceptionally long rallies, separated from the remaining observations by a pronounced gap in rally length.

Both HCC and MCC exhibit pronounced peaks in mean rally length at serves 22, 47, 48, and 65. These coincide with the four shallowest serve angles extracted from the gameplay recordings. All four peaks occur after the five-minute boundary in 99% of sessions, placing them in the period during which improved performance was interpreted as evidence of learning.

More generally, the mean rally lengths across serve numbers are highly correlated between HCC and MCC (Pearson’s *r* = 0.77, *p <* 0.00001).

While a gradual improvement in both groups could give rise to such a correlation, it would hardly explain the abrupt rises and falls in performance at precisely the same serve numbers. This striking correspondence suggests that the difficulty of individual ball serves strongly influences performance across cultures.

To investigate the most pronounced peak, we compare the distribution of rally lengths at serve 22 with that of the immediately subsequent serve, 23.

At serve 22, 13 rallies reached *exactly* 26 consecutive hits, with no rallies between 14 and 25 hits. Every rally exceeding 20 hits across all HCC sessions occurred at serve 22. By contrast, no rally at serve 23 exceeded three hits.

Kagan et al. (2022a) defined a long rally as one exceeding three consecutive hits. Serves 22, 47, 48, and 65 account for 38.7% of all such rallies and 85.5% of all rallies with ten or more consecutive hits.

The concentration of exceptionally long rallies at specific serve indices across both culture groups strongly suggests that serve-specific properties of the game substantially influence gameplay performance, irrespective of cell type. We therefore turn to the available gameplay recordings to investigate the serve sequences and their implications for task difficulty.

### 3.2 Extraction of serve sequences from gameplay recordings

The publicly available dataset reports the number of hits and completion time of each rally, but contains no information about the trajectory of the ball. To investigate whether particular serves were inherently easier than others, we therefore turned to frame-by-frame recordings of the original gameplay.

We analysed ten gameplay recordings provided by Cortical Labs for the BrainDish project at the 2023 Telluride Neuromorphic Workshop (BrainDish Project, 2023). The recordings originate from three chips (9501, 11614, and 11615) and comprise five MCC, one HCC, and four RST recordings. We verified their correspondence to the published experimental dataset (Kagan et al., 2022b) by exactly matching the timestamps of ball misses to the reported rally completion times. The HCC and MCC recordings lasted approximately 20 minutes each, whereas the RST recordings lasted approximately 10 minutes.

The Pong environment consists of a 600 × 600 pixel court and a 250-pixel-high paddle, reset to the centre at the beginning of each rally. The ball is served from (300, 300) with a constant horizontal speed of 2 pixels per frame and a vertical velocity ranging from *−* 2 to 2 pixels per frame. The horizontal velocity is always 2. A serve sequence is uniquely determined by the sequence of initial vertical ball velocities.

### 3.3 Stimulated cultures and Rest controls receive different serve sequences

From each gameplay recording, we extracted the initial vertical velocity of the ball at every serve, thereby recovering the sequence of serve angles.

All six HCC and MCC recordings exhibit exactly the same sequence of serve angles for as many serves as they have in common. The same holds for all four RST recordings. Crucially, however, the two sequences differ from one another (Table 8).

The stimulated cultures and their Rest controls were therefore systematically presented with different tasks. Since individual serves differ substantially in difficulty, differences in performance cannot naively be attributed to feedback stimulation without accounting for differences in the serve sequences themselves.

In section 3.7, we present compelling evidence that random stimulation following each miss caused the serve sequences to diverge. In Section 3.7, we present evidence that random stimulation following each miss caused the serve sequences to diverge. This mechanism also predicts that media-only controls receiving the same stimulation would have been exposed to the favourable serve sequence, a prediction we investigate in Section 3.8.

### 3.4 Shallow-angle serves require little or no paddle movement to hit the ball

Shallow-angle serves facilitate long rallies for two reasons. First, the ball initially reaches the paddle near the centre, where the paddle is reset at the beginning of each rally, requiring little or no movement to achieve the first hit. Second, and more importantly, a small vertical velocity results in small vertical displacements between successive paddle encounters. A paddle that successfully hits the ball once may therefore hit it repeatedly without moving, producing long rallies *without adaptive behaviour*.

Figure 3 illustrates this mechanism by comparing the ball trajectories of serves 22 and 23 with a stationary paddle. We see that the still paddle easily obtains 3 consecutive hits for the 22nd serve. While the same still paddle only obtains 1 hit for the serve angle at serve 23

**Figure 3:**
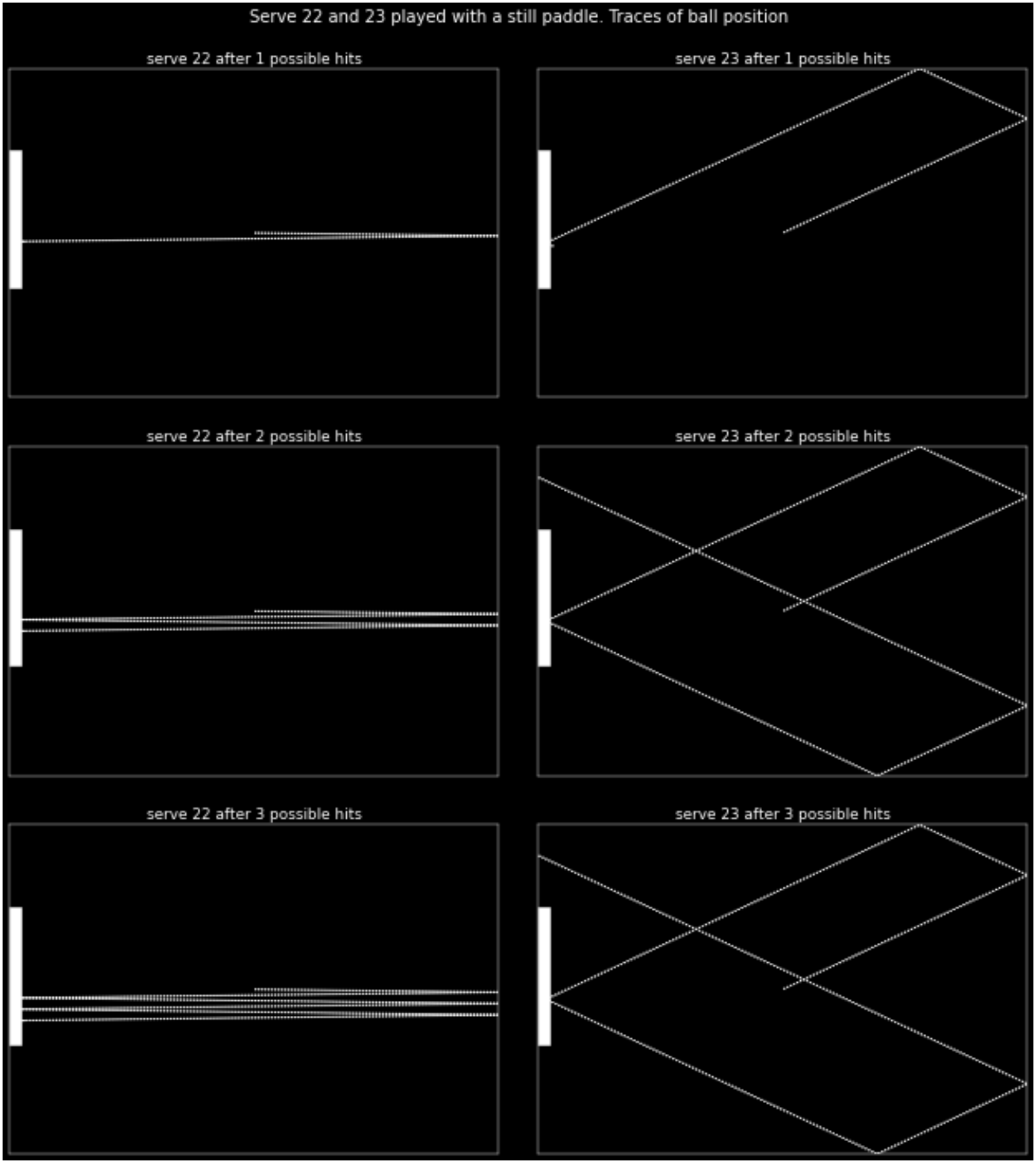
Simulated ball trajectories for serve 22 (left) and serve 23 (right). Rows show trajectories up to the first, second, and third possible paddle hits, respectively. The shallow angle of serve 22 allows repeated hits without paddle movement. We have made simulations that show all available rallies for all known gameplay files. The reader is strongly encouraged to take a look at: Github The ball reverses its vertical velocity upon hitting the top or bottom wall and its horizontal velocity upon hitting the paddle or opposite wall. Conditional on successful hits, the ball trajectory is therefore fully determined by its initial vertical velocity.

**Figure 4:**
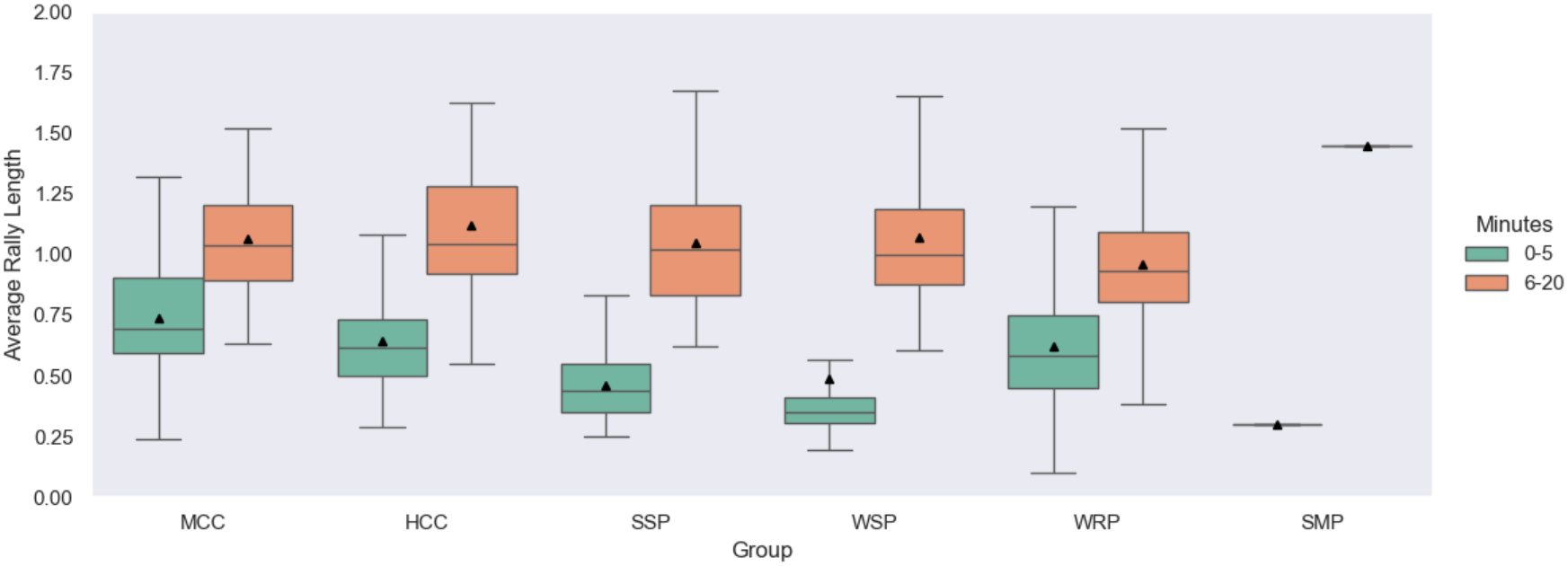
Mean rally length during the first five minutes (T1) and subsequent fifteen minutes (T2) for stimulated cortical cultures (MCC and HCC) and four non-adaptive controls exposed to the same serve sequence. Black triangles indicate group means.

### 3.5 Generalisation of the extracted serve sequences

The available gameplay recordings cover only a small fraction of the experimental dataset. We therefore investigate whether the extracted serve sequences were also used in the remaining sessions.

We identified two game configurations in the published dataset based on their rally durations. In one configuration, a zero-hit rally lasts 12.71 seconds, with each additional hit adding 5.90 seconds. In the other, these durations are 12.61 and 5.80 seconds, respectively. We refer to these as Engine A and Engine B. As all available gameplay recordings correspond to Engine A, we analyze the two configurations separately.

To identify groups exposed to the extracted serve sequences, we simulate a stationary paddle playing each sequence (for details see appendix 7.6). If a group was exposed to the same sequence, we expect its performance to peak at the same serve indices as the stationary paddle, reflecting the underlying difficulty of individual serves.

For each experimental group and engine, we therefore compute the Pearson correlation between the mean rally length by serve number and the rally lengths achieved by the stationary paddle on the extracted HCC/MCC serve sequence.

HCC and MCC under Engine A both exhibited very strong correlations with the simulated performance (*r* = 0.93 and *r* = 0.87, respectively, both *p <* 0.0001). Engine A accounts for 97.8% of HCC sessions and 82.8% of MCC sessions.

These results provide strong evidence that the serve sequence extracted from the gameplay recordings was widely shared among stimulated cell cultures.

Interestingly, the media-only controls (CTL) under Engine A also exhibited a significant, albeit weaker, correlation with the simulated performance (*r* = 0.33).

These controls consisted of microelectrode arrays containing culture medium but no neurons and were included to investigate whether electrical stimulation alone could account for the observed behaviour (Kagan et al., 2022a).

As we shall see, the very mechanism by which feedback stimulation appears to have altered the serve sequence 6 would also predict that CTL sessions receiving the same stimulation were exposed to the favourable serve sequence as MCC and HCC under Engine A.

We return to this prediction below (Figure 7).

We repeat the analysis using a stationary paddle exposed to the serve sequence extracted from the four RST recordings.

Conversely, only the Engine A RST group exhibited a strong correlation with simulated performance on the RST serve sequence (*r* = 0.91, *p <* 0.0001).

Together, these results support the hypothesis that HCC and MCC sessions under Engine A shared a common serve sequence, while RST sessions shared a different one. Neither sequence appears to have been systematically used under Engine B.

### 3.6 Stationary paddles outperform DishBrain in apparent learning

The preceding analyses show that the favourable serve sequence was shared by the stimulated cultures but not by the Rest controls (for the media-only controls, see Section 3.8) We investigate and find an underlying cause of this discrepancy in Section 3.7.

We reconstructed the original Pong environment and validated it against all ten gameplay recordings using the extracted serve velocities and recorded paddle positions. For more information see appendix 7.5.

To determine whether the favourable serve sequence alone can produce apparent learning, we simulated four non-adaptive controls exposed to the same serve sequence as the stimulated cultures.

Two controls used stationary paddles, either fixed at the centre of the court or at positions sampled from Rest recordings. The remaining two used moving paddles, either sampling individual movements independently or replaying entire movement sequences from Rest recordings.

It is clear that none of these paddles could adjust its behaviour in response to the ball or improve through experience.

#### Stationary middle paddle (SMP)

The paddle remained fixed at the centre of the court throughout the simulation.

#### Stationary sampled paddles (SSP)

To account for variability in paddle position, each paddle was assigned a fixed position sampled from the empirical distribution of paddle positions in RST recordings. This ensures that positions reflect actual gameplay and are selected independently of their performance.

#### Walking sampled paddles (WSP)

At each frame, paddle displacement was sampled independently from the centred empirical distribution of paddle displacements in RST recordings. This preserves the observed variability in movement while eliminating temporal dependencies and any responsiveness to the ball.

#### Walking Rest paddles (WRP)

To additionally preserve the temporal structure of spontaneous neuronal activity, we replayed complete paddle movement sequences recorded during RST gameplay. At the beginning of each rally, a recorded RST rally was randomly selected for playback. As these movements were recorded in the absence of sensory stimulation, they contain no information about the simulated ball trajectory.

Clearly none of the four controls can adjust their behaviour in response to the ball or learn from previous outcomes.

We simulated 2000 sessions of each of SSP, WSP and WRP and drew 10,000 random experiments of 131 sessions from each pool. Each experiment was analysed as in (Kagan et al., 2022a), with a paired t-test (two-sided, *α* = 0.05) on mean rally length in T1 and T2, counting only significant increases.

In all 10,000 simulated experiments for each stochastic control, the original performance criterion indicated significant improvement despite the complete absence of learning. Thus, under the extracted serve sequence, this criterion consistently classified non-learning systems as exhibiting apparent learning.

We furthermore wanted to test whether this learning was significantly different from the learning observed in the HCC. We therefore took improvement from all 2000 game sessions from each group and compared them to the improvement from the HCC.

Both stationary controls (SSP and SMP) exhibited significantly greater improvements in mean rally length than HCC. Among the moving controls, WSP exhibited a significantly greater improvement than HCC, whereas WRP exhibited a significantly smaller improvement (Table 3). Whether HCC exhibited greater improvement than a moving non-adaptive control therefore depended on how paddle movements were generated.

**Table 1:** Correlation between mean hits per serve (serves 2–70) and a still paddle at heights sampled from the Rest recordings (SSP, 2000 simulated games), by group and game engine. MCC and HCC: full-length sessions only (last rally after 1100 s). *n*: number of sessions; *r*: Pearson correlation. **Bold**: *p <* 0.0001.

|  |  | MCC | HCC | CTL | RST | IS |
|---|---|---|---|---|---|---|
| Engine A | *n* | 72 | 131 | 25 | 37 | 32 |
|  | *r* | **0.87** | **0.93** | 0.33 | −0.07 | −0.02 |
| Engine B | *n* | 15 | 3 | 55 | 5 | 6 |
|  | *r* | 0.03 | −0.13 | −0.22 | −0.17 | 0.08 |

**Table 2:** Correlation between mean hits per serve (serves 2–33) and a still paddle at heights sampled from the Rest recordings, playing the Rest serve sequence (SSP, 2000 simulated 10-minute games), by group and game engine. MCC and HCC: full-length sessions only (last rally after 1100 s); for RST, each session holds two 10-minute recordings. *n*: number of sessions; *r*: Pearson correlation. **Bold**: *p <* 0.0001.

|  |  | MCC | HCC | CTL | RST | IS |
|---|---|---|---|---|---|---|
| Engine A | *n* | 72 | 131 | 25 | 37 | 32 |
|  | *r* | 0.05 | −0.07 | 0.33 | **0.91** | 0.14 |
| Engine B | *n* | 15 | 3 | 55 | 5 | 6 |
|  | *r* | −0.15 | 0.00 | 0.08 | 0.36 | 0.00 |

**Table 3:** Mean rally length (hits) in the first 5 minutes and in minutes 6–20, and the change between them. MCC and HCC are real sessions; SSP, WSP and WRP are 2000 simulated games each; SMP is a single game with the paddle fixed at 175. *p*: Welch’s *t*-test for MCC; one-sample *t*-test of HCC’s changes against the group’s mean change for the controls.

| Group | 0–5 min | 6–20 min | Change | *p* vs. HCC |
|---|---|---|---|---|
| MCC | 0.74 | 1.06 | +0.33 | 0.006 |
| HCC | 0.64 | 1.12 | +0.48 | – |
| SSP | 0.46 | 1.05 | +0.59 | 0.007 |
| WSP | 0.49 | 1.07 | +0.58 | 0.015 |
| WRP | 0.62 | 0.96 | +0.34 | 4.6 × 10<sup>−4</sup> |
| SMP | 0.30 | 1.45 | +1.15 | 2.6 × 10<sup>−35</sup> |

Remarkably, a paddle remaining completely stationary at the centre of the court exhibited more than twice the improvement observed in either human or mouse cortical cultures (+1.15 vs. +0.48 and +0.33 hits, respectively).

The similarity extends beyond the aggregate improvement from T1 to T2. All four controls exhibit positive correlations with HCC performance across serve numbers (*r* = 0.54–0.91), with the strongest correlation observed for stationary sampled paddles (*r* = 0.91). It is clear that all four controls have short average rally lengths in the first 5 min. In the last 15 min the controls get their improvement from the same outliers, and have noticeable peaks in the 22th, 47th, 48th and 65th serve. The largest peak for SMP at serve 62 is unique and is explained by a serve angle of 28 degrees that “loops” the ball around to the middle for 10 consecutive trials.

Thus it seems clear that the performance at a given time, largely depends less on the system playing Pong than on the serve angle.

### 3.7 Random number stream desynchronization

Having established that stimulated cultures and Rest controls were exposed to different serve sequences, we now investigate the origin of this discrepancy.

The identical serve sequences within conditions strongly suggest the use of a pseudorandom number generator with a fixed seed. However, even with the same initial seed, serve sequences may diverge if random numbers are consumed differently across experimental conditions (Selmair, 2022).

Following each miss, stimulated cultures receive feedback at randomly selected electrodes at 5 Hz for 4 seconds (Kagan et al., 2022a), corresponding to exactly 5 × 4 = 20 stimulation events. If electrode selection and serve generation share a pseudorandom number generator, and each electrode selection consumes one random draw, each feedback period would consume 20 random numbers that would otherwise be used to generate subsequent serves.

Remarkably, this mechanism predicts precisely the displacement observed in the gameplay recordings. The first two serves are identical across conditions, while serves 3 and 4 of the stimulated cultures match serves 23 and 44 of the Rest controls exactly. This is consistent with the next serve being generated before feedback is delivered. Further matches cannot be tested due to the limited length of the Rest recordings.

The exact numerical matches and the displacement of precisely 20 additional random draws per miss provide extremely compelling evidence for this mechanism. Crucially, under this mechanism, only conditions receiving random feedback stimulation would exhibit this systematic displacement. It is precisely this displaced serve sequence that contains the exceptionally favourable shallow-angle serves after T1. Together with the correlation analyses, these findings strongly suggest that the favourable serve sequence was given to the stimulated HCC and MCC cultures for which learning was reported. Though it also entails that engine A CTL sessions should have used the same favorable sequence, more on this in the next session.

The experimental manipulation intended to induce learning thus appears to have inadvertently made the task itself easier over time specifically for the stimulated cultures, DishBrains.

### 3.8 Disentangling CTL

Of the 25 CTL sessions under Engine A, ten lasted only 10 minutes. These sessions cannot support the original comparison between the first five minutes (T1) and the subsequent fifteen minutes (T2).

We therefore analysed CTL performance separately by game engine and session duration.

When pooling all 80 CTL sessions, we reproduce the absence of significant improvement reported by Kagan et al. (2022a) (*p* = 0.591). Neither Engine B sessions nor the ten-minute Engine A sessions exhibit significant improvement (*p* = 0.254 and *p* = 0.274, respectively).

Remarkably, restricting the analysis to the 15 full-length Engine A sessions reveals a 34% increase in mean rally length, from 0.673 to 0.902 hits (paired *t*-test, *t*(14) = 2.85, *p* = 0.013).

Thus, matching the game engine and session duration of the stimulated cultures reveals statistically significant apparent learning in the original study’s own controls, despite the complete absence of neurons.

### 3.9 The Rest control compares different time intervals than the rest of the conditions

Figure 5 of Kagan et al. (2022a) defines T1 and T2 as the first five and remaining fifteen minutes of a continuous 20-minute gameplay session, respectively. Contrary to this description, the published data reveal that, for the Rest condition, T1 and T2 correspond to two separate 10-minute recordings, each starting from the beginning of the same serve sequence (Kagan et al., 2022b).

**Figure 5:**
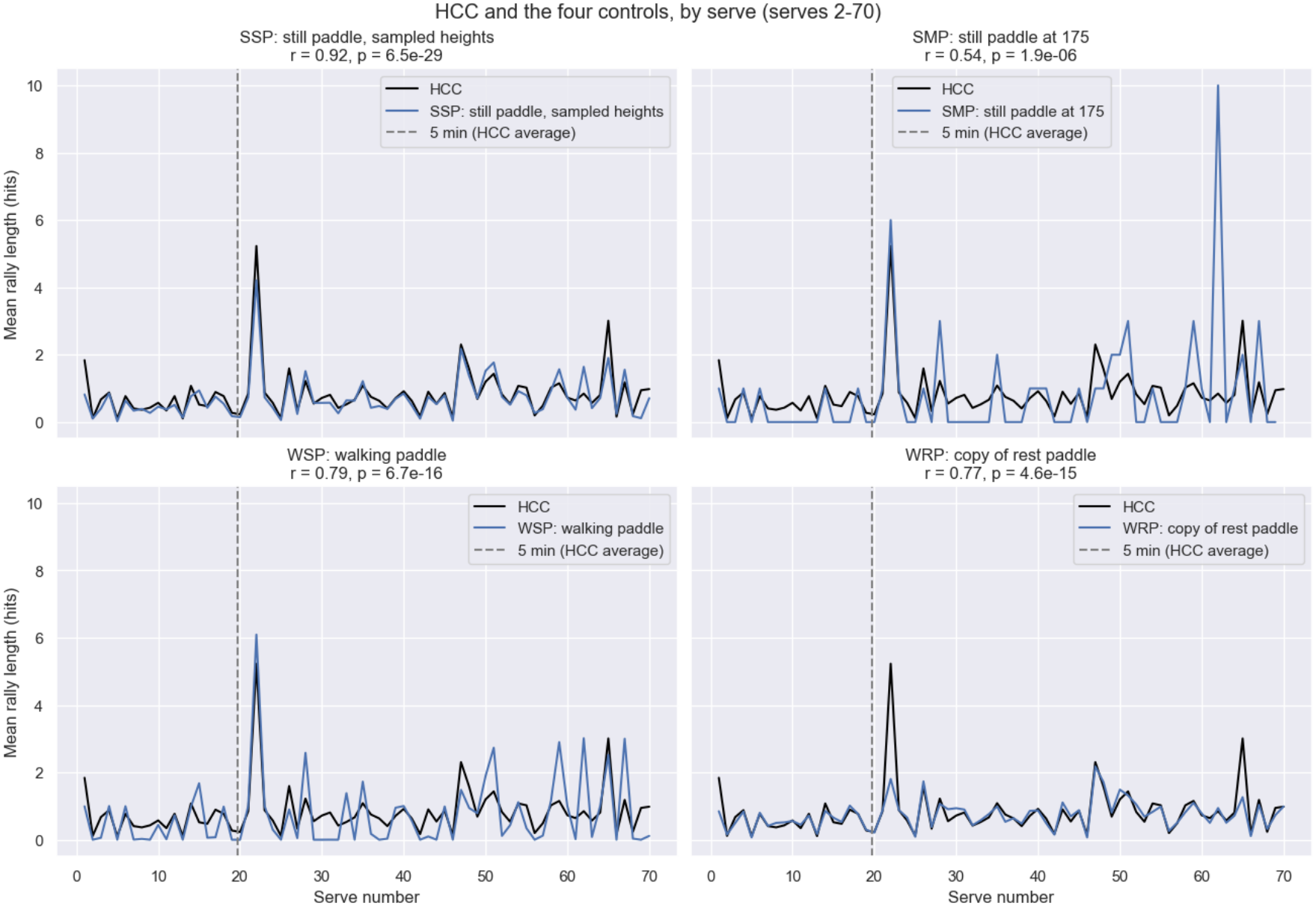
Mean rally length by serve number for stimulated human cortical cultures (black) and each of the four non-adaptive controls (blue). Pearson correlations are reported above each panel.

**Figure 6:**
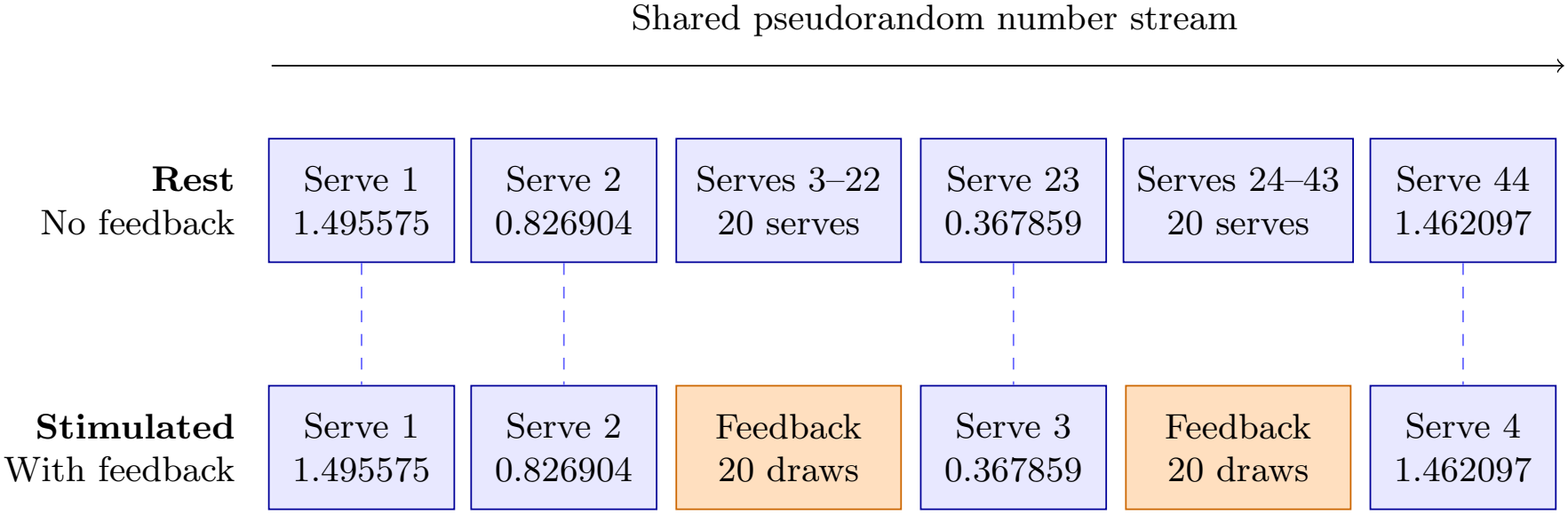
Proposed desynchronization of a shared pseudorandom number stream. Blue boxes represent serve generation, with the extracted initial vertical ball velocities given in pixels per frame. Dashed lines connect serves with identical velocities. Orange boxes represent the hypothesised consumption of 20 random draws during feedback stimulation.

This discrepancy has important methodological consequences. Even in the absence of random number stream desynchronization, stimulated cultures would have progressed through a continuous sequence of serves, whereas Rest controls would have encountered the initial portion of that sequence twice.

The Rest condition would therefore have failed to provide a valid control for systematic changes in task difficulty over time, irrespective of the randomization error identified above, because its resulting serves sequence is different from that of HCC and MCC under stimulation.

## 4 Additional biases in the measurement of learning

Apart from the favorable serve sequence that only the stimulated cultures get, that inevitably produces apparent performance improvements from T1 to T2, there are also several other serious problems with the very way they *measure* performance itself.

### 4.1 Disproportionate weighting of rallies

The most straightforward way to calculate average rally length is to divide the total number of hits by the total number of rallies, giving each rally equal weight.

Kagan et al. instead calculate the average rally length within each minute and subsequently average these minute-wise means. Since longer rallies leave less time for other rallies to occur, this procedure can disproportionately weight long rallies.

Table 4 illustrates this effect using three consecutive minutes of recorded gameplay. The 26-hit rally receives four times the weight of each remaining rally, inflating the average rally length from 3.44 to 9.08.

**Table 4:** Minute weighting in a human cortical culture (chip 7278, session 2, 19 Feb 2021).

| Minute | Hits per rally | Weight per rally | Mean hits |
|---|---|---|---|
| 7 | 26 | 1/3 | 26.00 |
| 8 | 1, 1, 0, 0 | 1/12 | 0.50 |
| 9 | 1, 2, 0, 0 | 1/12 | 0.75 |
| Mean across rallies 31/9 |  |  | **3.44** |
| Mean of mean of minutes (26 + 0.50 + 0.75)/3 |  |  | **9.08** |

Using, rally weighed measure instead of weighing by minutes, reduces the improvement, for HCC, MCC and all controls. This stems from the simple fact that long runs are not inflated in this new measure.

**Table 5:**
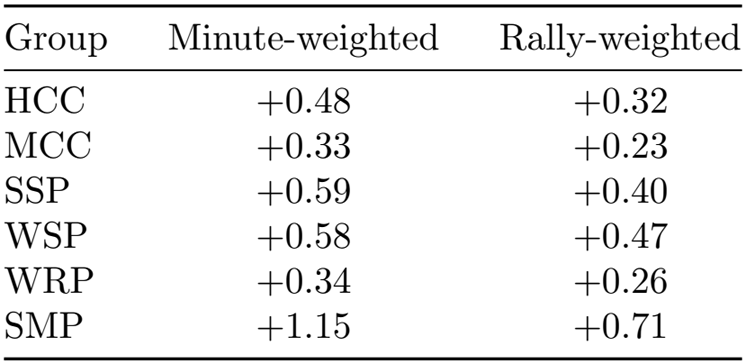
Change in mean rally length from the first 5 minutes to minutes 6–20, scored as in Kagan et al. (mean per minute, then over the minutes) and with every rally weighted equally. HCC and MCC: full-length Engine A sessions; SSP, WSP and WRP: 2000 simulated games each; SMP: a single game with the paddle fixed at the centre.

| Group | Minute-weighted | Rally-weighted |
|---|---|---|
| HCC | +0.48 | +0.32 |
| MCC | +0.33 | +0.23 |
| SSP | +0.59 | +0.40 |
| WSP | +0.58 | +0.47 |
| WRP | +0.34 | +0.26 |
| SMP | +1.15 | +0.71 |

**Table 6:** Rows in the main data file that repeat an earlier row of the same session (same elapsed time and hit count), by group and session tag. Fully doubled: sessions in which every rally appears twice. The RST matches come from the two different 10-minute recordings of a session and are separate rallies, not copies.

| Group | Tag | Sessions | Duplicate rows | Fully doubled |
|---|---|---|---|---|
| HCC | GFP_predictable_stim_test | 9 | 624 | 9 |
|  | GFP_predictable_stim_test_no_random_3 | 28 | 2007 | 27 |
| IS | in-silico_ratecode_spikes_reseed | 34 | 115 | 0 |
| RST | GFP_low_test_rate_code_random_3 | 2 | 5 | 0 |
|  | prim_test_rate_code_random_3 | 1 | 2 | 0 |
| Total |  | 74 | 2753 | 36 |

**Table 7:** Mean rally length (hits) in the first 5 minutes and in minutes 6–20, with each rally placed in the minute it ended or in the minute it started. MCC and HCC sessions (*n* = 204).

| Rally placed by | 0–5 min | 6–20 min | Change |
|---|---|---|---|
| End | 0.68 | 1.10 | +0.43 |
| Start | 0.69 | 1.10 | +0.41 |

**Table 8:** Initial vertical ball velocities (*v*_*y*_, pixels per frame) by serve number.

| Stimulated cultures (HCC/MCC) |  |  |  |  |  |  |  | Rest (RST) |  |  |  |
| No. | *v<sub>y</sub>* | No. | *v<sub>y</sub>* | No. | *v<sub>y</sub>* | No. | *v<sub>y</sub>* | No. | *v<sub>y</sub>* | No. | *v<sub>y</sub>* |
|---|---|---|---|---|---|---|---|---|---|---|---|
| **1** | **1.495575** | 19 | −0.579346 | 37 | −0.509766 | 55 | −0.306549 | **1** | **1.495575** | **23** | **0.367859** |
| **2** | **0.826904** | 20 | −0.721161 | 38 | −0.955048 | 56 | −1.907959 | **2** | **0.826904** | 24 | −1.262695 |
| **3** | **0.367859** | 21 | −1.396637 | 39 | 1.592072 | 57 | −1.714874 | 3 | −1.635223 | 25 | 1.896088 |
| **4** | **1.462097** | 22 | 0.035797 | 40 | 1.463440 | 58 | 1.317810 | 4 | 0.862640 | 26 | −1.563812 |
| 5 | 0.703156 | 23 | −1.392090 | 41 | 0.272858 | 59 | 1.157990 | 5 | −1.627136 | 27 | 1.531830 |
| 6 | −1.503387 | 24 | −1.686798 | 42 | 0.822052 | 60 | −1.414612 | 6 | −0.956146 | 28 | 1.492371 |
| 7 | −0.912292 | 25 | 0.766968 | 43 | −0.356049 | 61 | 0.411133 | 7 | 0.218475 | 29 | −0.461304 |
| 8 | −0.951019 | 26 | −0.215240 | 44 | −0.482391 | 62 | 1.062805 | 8 | −0.811951 | 30 | −0.664215 |
| 9 | −1.861542 | 27 | 0.972504 | 45 | 1.519287 | 63 | 0.359985 | 9 | −1.851257 | 31 | 0.618805 |
| 10 | −1.667206 | 28 | 1.178406 | 46 | 0.735077 | 64 | −1.432465 | 10 | −1.820587 | 32 | 0.457550 |
| 11 | −0.942932 | 29 | 1.838593 | 47 | −0.128479 | 65 | 0.081268 | 11 | −0.867462 | 33 | −1.106964 |
| 12 | −1.633881 | 30 | 1.833466 | 48 | −0.201538 | 66 | −1.949982 | 12 | −0.756104 | 34 | 0.036713 |
| 13 | 0.549774 | 31 | 1.825317 | 49 | 1.626465 | 67 | 1.152740 | 13 | −1.764679 | 35 | 0.400604 |
| 14 | 1.539673 | 32 | −1.835999 | 50 | −1.242188 | 68 | 0.956879 | 14 | 0.453949 | 36 | −1.501312 |
| 15 | 1.046356 | 33 | 1.042389 | 51 | −1.166870 | 69 | 1.962616 | 15 | −0.851013 | 37 | −1.743195 |
| 16 | −0.975403 | 34 | −0.448700 | 52 | −0.346222 | 70 | −0.341522 | 16 | 0.737518 | 38 | −0.947723 |
| 17 | −0.360168 | 35 | 1.261139 | 53 | −1.028748 | 71 | 0.858063 | 17 | −0.356689 | 39 | −1.028717 |
| 18 | −1.566162 | 36 | 0.333405 | 54 | 1.324585 | 72<sup>†</sup> | −0.023712 | 18 | 1.133148 | 40 | 0.544159 |
|  |  |  |  |  |  |  |  | 19 | −1.519928 | 41 | 1.531738 |
|  |  |  |  |  |  |  |  | 20 | 0.690491 | 42 | 1.847076 |
|  |  |  |  |  |  |  |  | 21 | 1.917786 | 43 | −0.573456 |
|  |  |  |  |  |  |  |  | 22 | 0.906891 | **44**<sup>†</sup> | **1.462097** |

**Bold** values match exactly before rounding. Stimulated serves 1, 2, 3 and 4 match Rest serves 1, 2, 23 and 44, respectively. <sup>†</sup> Recorded at reset; play did not resume before recording ended.

## 5 Discussion

Our reanalysis reveals a fundamental flaw in the experimental design of Kagan et al. (2022a): the stimulated neuronal cultures and their controls were exposed to different sequences of ball serves.

The favourable sequence was given to the stimulated cultures and, apparently, to the 15 full-length media-only control sessions under Engine A, but not to the Rest controls. These 15 control sessions show the same apparent learning, which was not reported in the original study. Explained by the exceptionally easy serves occurring almost exclusively after the initial five minutes of gameplay.

We find compelling evidence that this discrepancy arose inadvertently from random feedback stimulation consuming numbers from the same pseudorandom number stream used for serve generation. The experimental intervention intended to induce learning thus appears to have systematically favoured the very cultures in which learning was subsequently reported.

Using a validated reconstruction of the original Pong environment, we exposed four non-adaptive controls to the favourable serve sequence. These included stationary paddles and paddles whose movements were derived from recordings of unstimulated neuronal cultures. None had access to sensory information about the game or any mechanism for learning from experience. Nevertheless, three of four controls exhibited comparable or greater improvements in performance than the stimulated neuronal cultures. The principal behavioural evidence for learning in DishBrain can thus be reproduced entirely without learning.

Considerable research has since been devoted to explaining and building upon the apparent learning reported by Kagan et al. (2022a). Biological neuronal cultures have been credited with superior sample efficiency relative to deep reinforcement learning algorithms (Khajehnejad et al., 2025). Yet an increase in performance that can be reproduced by a stationary paddle provides no basis for estimating how rapidly a biological network learns.

The apparent learning has also motivated theoretical accounts based on active inference and further arguments for sentience in cultured neuronal networks (Friston et al., 2025), as well as investigations into the neuronal mechanisms purportedly underlying successful learning (Khajehnejad et al., 2026). These interpretations rest on a behavioural phenomenon that, as we have demonstrated, requires neither neuronal adaptation nor neuronal activity to reproduce.

While we cannot exclude the possibility that the neuronal cultures learned during gameplay, there is no reason to attribute the observed improvement in performance to such learning. Had neuronal learning contributed substantially to this improvement, one would reasonably expect the stimulated cultures to exhibit greater improvements than non-adaptive controls exposed to the same serves. They did not do so consistently: HCC improved less than three of the four controls and more than only one (WRP). Whatever learning may have occurred, it was insufficient to produce an improvement in performance greater than that achieved by not moving the paddle at all.

Given systematic differences in task difficulty between conditions, and disproportionate weighting of long rallies, determining whether any neuronal learning occurred at all is exceedingly difficult from the original experiment.

There is an urgent need for a new experimental demonstration of the learning reported by Kagan et al. (2022a). Such a demonstration must ensure comparable task difficulty across experimental conditions and throughout the learning period, employ unbiased measures of performance, and establish that improvements exceed those achievable by systems incapable of learning.

Until such evidence is available, the remarkable learning capabilities attributed to DishBrain remain unsubstantiated.

To obtain a complete account of how serve sequences diverged across experimental conditions, including the remaining control groups, we have requested the full set of frame-by-frame recordings of ball and paddle positions and the original pong engine from Brett Kagan and Cortical Labs.

## 7 Appendix

### 7.1 Contact

Questions regarding this study, its methodology, or the accompanying analysis code may be directed to:

- Johannes Tang Reuss:
- Anton Wøldike Friis

#### 7.2 Code and Data Availability

All analysis code, including our reconstruction of the Pong engine and the implementation of the simulated control conditions, is available at: https://github.com/AntonVii/DishBrain_Beaten_by_Stationary_Paddles-

All analyses were done in Python (version 3.10) with NumPy (Harris et al., 2020) and pandas (McKinney, 2010); paired *t*-tests, one-sample *t*-tests, Welch’s *t*-tests and Pearson correlations were computed with SciPy (Virtanen et al., 2020), and figures were made with Matplotlib (Hunter, 2007) and seaborn (Waskom, 2021).

The original experimental data are publicly available through the OSF repository accompanying Kagan et al. (2022a):

https://osf.io/5u6qv/

The gameplay recordings used to extract the serve sequences and validate our Pong reconstruction were obtained from the BrainDish project repository of the 2023 Telluride Neuromorphic Workshop: https://github.com/neuromorphs/BrainDishSiMulator/tree/main/data/cortical_labs_data

The original datasets are not redistributed in our repository. Instructions for obtaining the required files and reproducing our analyses are provided in the accompanying README.

#### 7.3 Other Identified Issues in the original analysis

##### 7.3.1 Duplicated Rows

When going through the original dataset *in_vitro_cells_sentience_main_df*.*csv*, we found that multiple rows and even whole sessions were duplicated. We identified a duplicate as a match on the following columns, date, chip, session number, tag, elapsed seconds and hit count.

In all of our analysis we chose to remove all duplicates, from looking at the code files from the original paper, we have no reason to believe that the authors handled duplicates in any way. Our own analysis and the authors, does not seem to change depending on whether these are included or excluded.

We also found that not all MCC and HCC sessions ran for the full 20 min and some stopped at 10 min. We decided to exclude all sessions that lasted less than 1100 s. This was a single HCC trial and 14 MCC sessions.

##### 7.3.2 Assignment of rallies to time intervals

Rallies are assigned to T1 or T2 according to when they end. Consequently, two rallies starting at exactly the same time shortly before the five-minute boundary may be assigned to different periods solely because one lasts longer. The shorter rally may contribute to T1, while the longer rally contributes to T2. This introduces a bias in favour of T2, as the outcome being measured (rally length) itself influences the period to which it is assigned. In this particular study the effect of this was small, but it is an effect that can artificially create a significant improvement, and it needs to be accounted for in a replication of learning.

#### 7.4 Full extracted serve sequences of HCC, MCC and RST

#### 7.5 Reconstruction of the Pong engine

Our reconstructed Pong Engine can be seen in our analysis code. We reconstructed the dynamics of Engine A in Python using single-precision floating-point arithmetic (float32) and a temporal resolution of 10 ms per frame.

The court measures 600 × 600 pixels, with a 250-pixel-high paddle on the left. Each rally begins at (300, 300) with horizontal velocity *v*_*x*_ = 2 pixels per frame and vertical velocity *v*_*y*_ extracted from the corresponding recorded serve.

At each frame, collisions are evaluated before updating the ball position. Collisions with the horizontal walls reverse *v*_*y*_, while collisions with the right wall reverse *v*_*x*_. A paddle hit occurs when the ball moves leftwards, *x ≤* 10, and its vertical position lies within the paddle’s vertical extent. Upon a hit, *x* is reset to 10 and *v*_*x*_ is reversed.

A miss occurs when the ball reaches *x ≤* 0 without hitting the paddle. Each miss is followed by an 8.21-second pause before gameplay resumes.

Under these dynamics, successive misses are separated by 12.71 + 5.90*h* seconds, where *h* denotes the number of hits in the intervening rally.

Across approximately 960,000 frames, the simulator reproduced the entire sequence of hits and misses at their exact recorded frames. Horizontal ball positions matched exactly, with a mean absolute vertical deviation of only 0.0022 pixels on a 600-pixel-high court. The reconstruction thus preserves the exact rally lengths and completion times underlying the original study’s measure of learning.

#### 7.6 Details about Simulation and Distributions of Movement and Positions of bat

To make the simulations used for control, we chose to rely on known game-play statistics to varying degrees. This was all done based on the 4 RST gameplays from the Github repository (BrainDish Project, 2023). We chose to use only positions and velocities from when the ball was moved, so the data was not inflated by between trial still positions.

The Sampled Still Paddle (SSP) had a constant placement throughout the whole session, which was drawn from the distribution of rest placements figure 8 (bottom, left).

**Figure 7:**
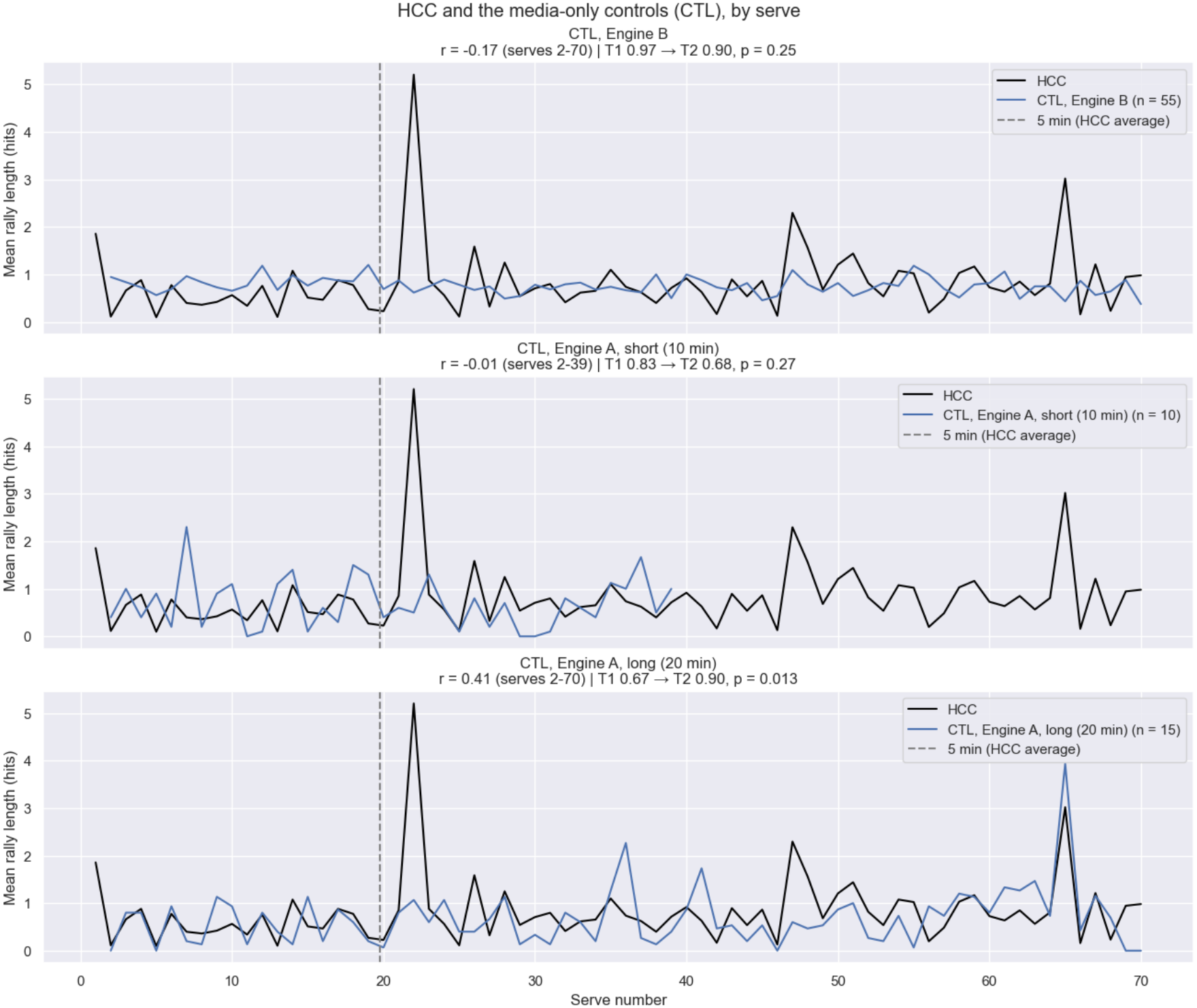
Mean rally length in media-only controls (CTL), stratified by game engine and session duration. Only full-length Engine A sessions exhibit a statistically significant increase in mean rally length at the session level.

**Figure 8:**
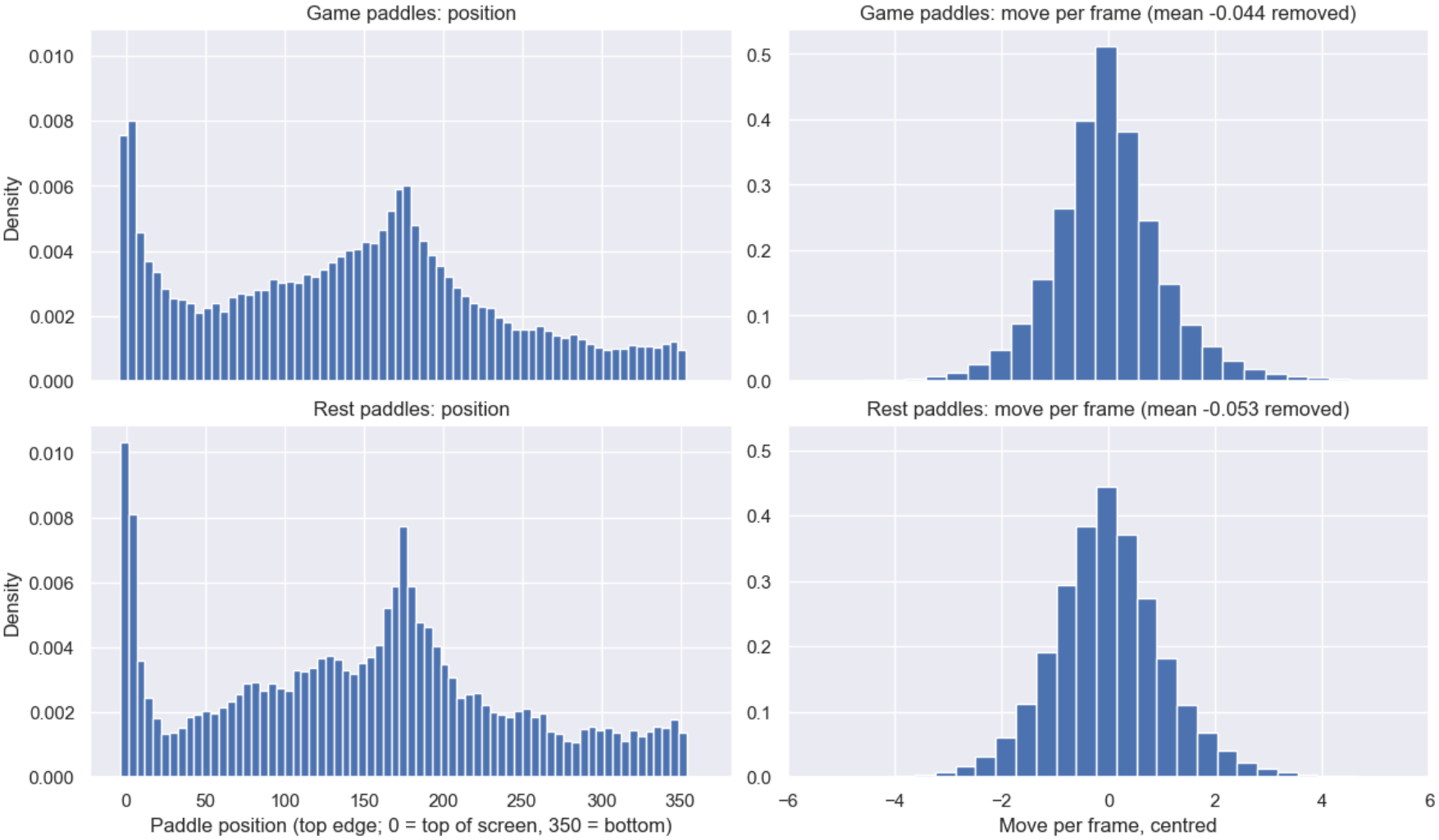
The first row shows MCC and HCC gameplay position(left) and velocity (right). The second row displays REST position(left) and velocity (right). This was taken from the known gameplays (BrainDish Project, 2023). The spike seen at 0.0 is probably explained by the engine resetting the position 0.0 when the paddle overshoots at the top

The Walking Sampled Paddle (WSP) started all trials at the center of the game screen, and then moved by sampling a velocity from the RST velocities, see figure 8 (bottom, right). Here we filtered away any movements greater than 20 pixels, to ensure none of the movements stemmed from the paddle resetting to the middle position.

#### 7.7 The serve sequences for deep reinforcement learning

In (Khajehnejad et al., 2025) the learning of the HCC and MCC was compared to three different Reinforcement learning algorithms. It was found that none of them showed any learning.

To test whether the same serve sequence was present we decided to simply check whether there was any statistical correlation between performances. Splitting the DQN into two halves and checking the Pearson correlation between halves a correlation of *r* = *−* 0.07 was found, showing no significant correlation. Furthermore there was no correlation to the known serve sequences for the HCC and MCC.

Figure 9 strikingly shows almost no variance in average rally length between serve numbers. This is exactly what one would expect from a randomized seed generating the serve sequences. Therefore it seems most likely that these RL algorithms were exposed to randomized serve sequences, differing for each session.

**Figure 9:**
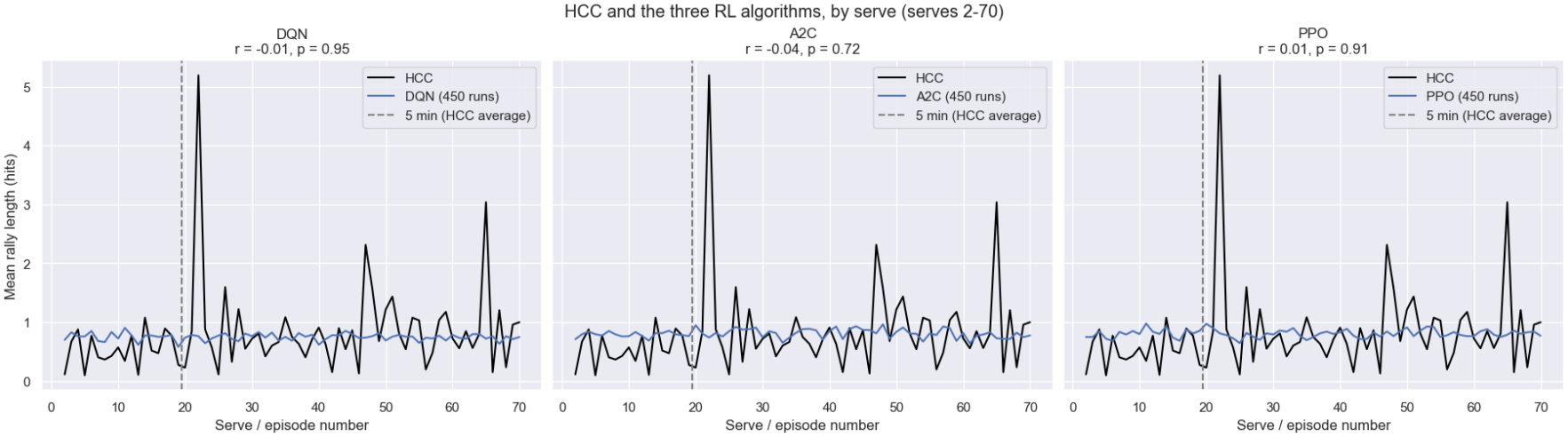
Mean rally length by serve number for stimulated human cortical cultures (black) and each of the three RL algorithms (blue). Pearson correlations are reported above each panel.

With the present publicly available code and data, we can not with certainty conclude, what serve sequences where used for the RL-algorithms. We have reached out to Cortical Labs, to ask whether we can gain access to the gameplay data for all RL algorithms, as well as the python file that generates the serve velocities.

If the serve sequences varies between all RL sessions it would explain the lack of improvement and as such the apparent difference between Biological Neurons and RL-algorithms, would simply reflect that they played a different game.

